# Adapting protein language models to the candidate pool: Transductive learning for antibody developability under distribution shift

**DOI:** 10.64898/2026.12.15.774388

**Authors:** Ziko Masud, Mehdi Boroumand

**Affiliations:** AI Applications, Enterprise AI, AstraZeneca; Machine Learning & AI, BioPharmaceutical Development, AstraZeneca

## Abstract

Early developability assessment of antibody candidates helps prevent downstream attrition in therapeutic discovery. At deployment, machine learning models face both sequence distribution shift and class-prior shift across screening campaigns, while labeled data remain scarce. Although unlabeled candidate pools are available at screening time, leveraging them to adapt PLM-based predictors under distribution shift remains underexplored. We present a standardized evaluation comparing zero-shot likelihoods, linear probes, learnable feature transformations (FT) on frozen embeddings, LoRA fine-tuning, and Gini-TIM, a transductive objective that leverages unlabeled candidate pools without test labels. Across two curated developability benchmarks (scFv expression and nanobody polyreactivity) spanning relatives-present IID, held-out-CDR, sequence-novelty, and prevalence-shift settings, FT provides substantial improvements in the label-scarce, relatives-present scFv setting, while Gini-TIM offers modest, setting-dependent additional gains. Under CDR holdout, no method uniformly dominates, and LoRA heads degrade at default decision rules despite preserving ranking signal. On large-scale nanobody datasets, Gini-TIM matches strong linear probes, improving performance primarily where probes are weak. Curated datasets, group-disjoint splits, and code are available at https://github.com/AstraZeneca/PLM-Developability.

## 1 Introduction

Early developability assessment is a critical bottleneck in therapeutic antibody discovery and molecular engineering. Identifying biophysical liabilities—such as poor recombinant expression, aggregation, high viscosity, self-association, and polyspecificity or non-specific binding—at the earliest screening stages substantially reduces downstream clinical attrition, shortens development timelines, and lowers manufacturing costs [1, 8, 10, 21]. Although experimental assays provide quantitative sequence-property landscapes, they remain throughput-limited and costly, motivating computational triage of large candidate libraries prior to synthesis.

Protein language models (PLMs) trained on evolutionary-scale sequence corpora learn rich contextual, evolutionary, and biochemical patterns without explicit supervision [15, 19]. To capture immunological patterns underrepresented in general protein databases, specialized PLMs have been trained directly on repertoire data from the Observed Antibody Space [12, 18], including AbLang [17], AntiBERTa [13], IgLM [20], and paired-chain architectures like IgBERT and IgT5 [11]. Concurrently, structure-informed models such as SaProt [22], ProSST [14], and IgBlend [16] incorporate backbone geometry directly into pretraining to expose geometric and biophysical signals. In typical screening pipelines, fixed-length embeddings extracted from these frozen backbones feed lightweight supervised classifiers, enabling rapid inference across candidate libraries.

In real-world deployment, however, biotherapeutic screening pipelines face two pervasive constraints: severe label scarcity and distribution shifts across screening campaigns. Candidate pools routinely encounter both sequence distribution shifts, such as mutational diversification focused on complementarity-determining regions (CDRs) unseen during training, and class-prior shifts, where liability prevalence varies widely across discovery campaigns. Standard inductive models trained solely on historical cohorts may exhibit degraded performance or miscalibrated decision thresholds under such shifts.

Transductive inference and test-time adaptation offer a principled solution by leveraging the unlabeled candidate pool (the query set) during inference to adapt representations and refine decision boundaries [3, 9, 24]. This setup naturally aligns with antibody screening workflows, where candidate batches from synthesis or design are fully available prior to experimental labeling. The unlabeled pool thus acts as task-specific context available at inference time, allowing the model to condition its decision boundary on the campaign at hand. One such framework is Transductive Information Maximization (TIM) [4], which jointly optimizes a supervised loss on labeled training data and a mutual information objective over the unlabeled query pool. However, standard TIM implicitly assumes a uniform query class balance, which fails under prevalence shift. While *α*-TIM [23] generalizes this objective using Tsallis *α*-entropies, it introduces a sensitive hyperparameter (*α*) that cannot be reliably tuned without query labels. To address this limitation, we evaluate **Gini-TIM**, a fixed-order transductive adaptation variant of 23 that uses Gini impurity for conditional prediction sharpening and aligns query predictions with a dynamically estimated class prior, without requiring query labels or entropy-order tuning.

Here, we present a standardized benchmark comparing adaptation strategies for pretrained protein language models in antibody developability prediction. Rather than seeking a universally superior method, we ask when adaptation beyond fixed pretrained representations is beneficial under different deployment conditions. We evaluate zero-shot likelihood scoring, linear probes on frozen embeddings, lightweight feature transformation (FT), parameter-efficient fine-tuning via LoRA [7], and Gini-TIM, a transductive adaptation strategy that uses the unlabeled candidate pool to refine predictions without query labels. Across two curated public benchmarks, scFv recombinant expression (2,801 sequences) and VHH polyreactivity (135,208 sequences), we evaluate these strategies under settings spanning scarce labels with sequence relatives present, held-out-CDR distribution shift, group-disjoint sequence novelty, and class-prevalence shift. We assess several metrics including both ranking (AUC-PR, AUC-ROC) and threshold-dependent classification (MCC, F1) to distinguish useful ranking signal from decision-boundary failures under distribution shift. Together, the benchmark identifies when additional adaptation is beneficial, when simpler approaches remain competitive, and where current strategies fail. All curated datasets, fixed splits, and code are publicly released to support reproducible evaluation of future approaches.

## 2 Materials and methods

We first describe the two curated developability benchmarks and their distribution-shift splits, followed by the feature representations, prototype classification heads, and the Gini-TIM transductive learning objective. Finally, we detail the training protocols and evaluation metrics. All methods are evaluated under a unified protocol with fixed splits, features, and evaluation criteria.

### 2.1 Datasets and splits

We curated two antibody developability benchmarks from public deep mutational scanning and screening repertoires, systematically removing ambiguous sequences and defining partition splits that each isolate a specific distribution shift.

#### 2.1.1 scFv-expression benchmark

##### Source data and curation

We curated expression measurements derived from the yeast-display Tite-Seq 4-4-20/fluorescein saturation mutagenesis screen of Adams *et al*. [2], distributed via FLAb2 [5]. The raw dataset contains 10,970 records detailing expression ratios (*ER*) alongside paired heavy- and light-chain sequences. Because identical sequence pairs were measured across multiple experimental replicates, we grouped entries by unique (V_H_, V_L_) pairs and collapsed duplicate measurements to their median *ER*. This consolidation prevents data leakage across partitions and yielded 2,803 unique protein sequences.

##### Library assignment and wild-type anchor

The underlying library mutates a 10-residue window within either CDRH1 or CDRH3 of a single antibody scaffold, leaving the light chain invariant. We mapped wild-type (WT) sequences using canonical reference motifs reported by Adams *et al*. [2] (`TFSDYWMNWV` in CDRH1; `GSYYGMDYWG` in CDRH3). Using exact substring matching against the aligned heavy chains, sequences were partitioned into the CDRH1 library (mutated CDRH1, WT CDRH3; *N* = 1,394), the CDRH3 library (mutated CDRH3, WT CDRH1; *N* = 1,406), and the WT control (both WT motifs present, median *ER* = 1.005; *N* = 1). Two sequences lacking both canonical motifs were excluded, yielding a final benchmark of 2,801 unique sequences. **Binary developability label**. In the source assay, *ER* is normalized such that synonymous WT variants average 1.0. To mitigate experimental noise from flow-cytometric sorting while enforcing a rigorous triage threshold, we define a binary label where a variant is considered developable (good expresser, *y* = 1) if and only if its median expression is at least 90% of the WT level: *y*_*i*_ = *I* (*ER*_median_(*i*) ≥ 0.9 *· ER*_WT_). This criterion identifies 549 positive variants (19.6% positive prevalence), framing the task as candidate prioritization for downstream screening.

##### Evaluation splits

We established three distinct split regimes:

- **IID-Pooled:** An 80/10/10 stratified split across all 2,801 sequences, allocating 2,240 training, 280 validation, and 281 test sequences with 19.6% positive prevalence.
- **CDRH1**→**CDRH3:** The CDRH1 mutational library is split 7:1 for training and validation. Models are trained on the training partition plus the WT sequence (*N* = 1,220) and evaluated on the entire CDRH3 library (*N* = 1,406; positive prevalence, 14.7
- **CDRH3**→**CDRH1:** Conversely, the CDRH3 mutational library is split 7:1 for training and validation. Models are trained on the training partition plus WT (*N* = 1,231) and evaluated on the entire CDRH1 library (*N* = 1,394; positive prevalence, 24.5

IID-Pooled is label-scarce and imbalanced but may contain close relatives across train and test, whereas the cross-CDR splits additionally impose a stringent shift in mutational context and class prevalence. We release the remaining 12.5% of each CDR library (175 and 176 sequences) as validation partitions.

#### 2.1.2 VHH-polyreactivity benchmark

##### Source data and curation

We constructed a large-scale nanobody polyreactivity benchmark from the synthetic yeast-display screen of Harvey *et al*. [6]. Clones selected from an insect-cell membrane polyspecificity reagent (PSR) assay were sorted into low-PSR (non-polyreactive, *y* = 0) and high-PSR (polyreactive liability, *y* = 1) pools and sequenced. Starting from 141,474 IMGT-annotated entries, we reconstructed full-length sequences and removed clones with CDR lengths outside the designated study ranges (CDR1 of 8 residues, CDR2 of 8–9 residues, CDR3 of 6–22 residues; 6,239 sequences removed, including 270 lacking CDR3 annotations). Thirteen sequences observed in both pools with conflicting labels were removed, yielding 135,208 unique, curated VHH sequences (65,711 non-polyreactive, 69,497 polyreactive; 51.4% positive prevalence).

##### Group-disjoint split construction

Sequence redundancy in combinatorial libraries poses severe data-leakage risks: within the 135,208 curated sequences, 99.6% of the 14,336 multi-copy CDR1+CDR2+CDR3 combinations and 98.3% of the 22,582 multi-copy CDR1+CDR2 pairs share identical labels. Standard random partitioning would therefore reward models for memorizing near-identical clones. To prevent leakage, we constructed a bipartite graph linking any two sequences sharing either an identical CDR1+CDR2 combination or an exact CDR3. Connected components define disjoint homology groups, which are partitioned as indivisible units into training, validation, and test subsets.

- **Split A** (sequence novelty): Homology groups were partitioned using stratified 7:1:2 group folds, preserving balanced class prevalences across partitions (train *N* = 94,653, validation 13,644, test 26,911). No full-length sequence, CDR1+CDR2 pair, or CDR3 loop is shared between partitions. Test sequences exhibit a median edit distance of 12 (mean 12.3, range 2–36) to their nearest training neighbor, with only 0.2% and 3.1% lying within 2 and 5 edits, respectively.
- **Split B** (prevalence shift): To evaluate adaptation under compound sequence novelty and severe class-prior shift, we selectively subsampled homology groups from Split A to enforce a 30.3% positive rate in training/validation (mimicking early discovery campaigns with low liability rates) and a 69.8% positive rate in test (mimicking liability-enriched triage batches). Split B retains 94,917 sequences (70.2% of the dataset) while strictly preserving group-disjointness (median test nearest-neighbor distance of 12; train *N* = 65,517, validation 9,677, test 19,723).

While an alternative split was proposed by NbBench [25] using MMseqs2 at 70% sequence identity, their formulation clustered positive and negative classes independently prior to merging and retained uncurated sequences with conflicting labels or anomalous CDR lengths. Nevertheless, we report comparative benchmark evaluations on the NbBench split in the appendix.

### 2.2 Feature representations and baselines

Each antibody sequence is mapped to an *L*_2_-normalized fixed-length embedding **x**_*i*_ ∈ ℝ^*D*^. We evaluate two state-of-the-art protein language models: **ESM-2 t33-650M** [15]: A general-purpose masked language model trained on evolutionary-scale sequences. **SaProt-PDB** [22]: A structure-aware PLM pretrained on interleaved sequence–structure tokens. To evaluate the intrinsic representation without requiring explicit experimental 3D structures, all structure tokens are replaced with the mask placeholder #, operating the model strictly in sequence-only mode. For both PLMs, sequence representations are generated via mean-pooling across residue embeddings from the final transformer layer.

As a non-PLM baseline, we evaluate **OneHot**, the mean one-hot encoding of the aligned sequence, computed by averaging per-residue binary amino-acid vectors across the sequence length. On scFv-expression this covers the aligned heavy and light chains; on VHH-polyreactivity it covers the single aligned heavy-chain domain. For parameter-efficient fine-tuning, PLMs are adapted on the labeled training set using Low-Rank Adaptation (LoRA; Hu et al. 7) and subsequently frozen before extracting downstream embeddings (see appendix: LoRA configuration).

### 2.3 Classifier and feature transformation

Downstream classification uses a distance-based prototype classifier, optionally preceded by a lightweight learnable feature transformation, trained via supervised or transductive objectives while keeping the underlying PLM frozen.

#### Linear probe (prototype classifier)

Classification probabilities are parameterized by learnable class prototypes ***θ*** ∈ ℝ^*C×D*^, where ***θ***_*c*_ ∈ ℝ^*D*^ denotes the centroid for class *c* ∈ *{*1, …, *C}*. Class assignment follows a temperature-scaled Euclidean distance:

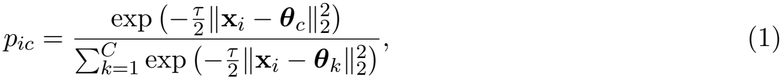

where *τ >* 0 controls the sharpness of the distance metric (fixed at *τ* = 15). Class predictions follow the standard maximum a posteriori rule (*ŷ*_*i*_ = argmax_*c*_ *p*_*ic*_) with no post-hoc threshold tuning. We designate this untransformed baseline the *linear probe*.

#### Feature transformation (FT)

To test whether non-linear latent signals remain unexploited in frozen PLM embeddings, we insert a lightweight transformation layer prior to prototype scoring:

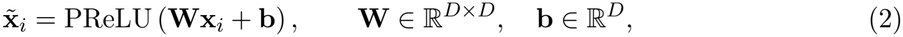

where transformed features 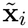 are *L*_2_-normalized before distance calculation. To ensure stable convergence, FT optimization is activated after a delay of *t*_ft_ = 30 optimization steps (full-batch iterations for scFv; epochs for VHH), allowing prototypes to first align with the global geometry of the frozen embedding space.

### 2.4 Gini-TIM: transductive adaptation objective

Transductive learning leverages the unlabeled query cohort *Q* available at deployment alongside the labeled support set *S* (Fig. 1). Let **p**_*j*_ = [*p*_*j*1_, …, *p*_*jC*_]^⊤^ denote the predicted class distribution for query sequence *j* ∈ *Q*, and let 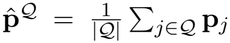 represent the empirical marginal query distribution. Gini-TIM minimizes the composite objective:

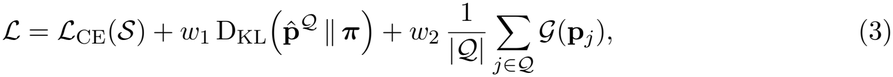

where *ℒ*_CE_(*S*) denotes the class-weighted cross-entropy on labeled samples: 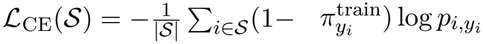, with 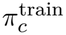 representing the empirical training class frequency. The conditional regularization term *G*(**p**) is the Gini impurity: 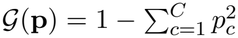, which is equivalent to the Tsallis entropy at order *α* = 2 up to a constant scalar factor. Regularization weights are fixed a priori at *w*_1_ = 0.5 and *w*_2_ = 0.1 across all benchmarks. The vector ***π*** represents the target class prior of the query pool. Because true test prevalence is unknown at deployment, ***π*** is estimated iteratively from the model’s mean query predictions 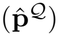 and refreshed on a predetermined schedule (see appendix: Training configuration) without using any test labels.

**Figure 1:**
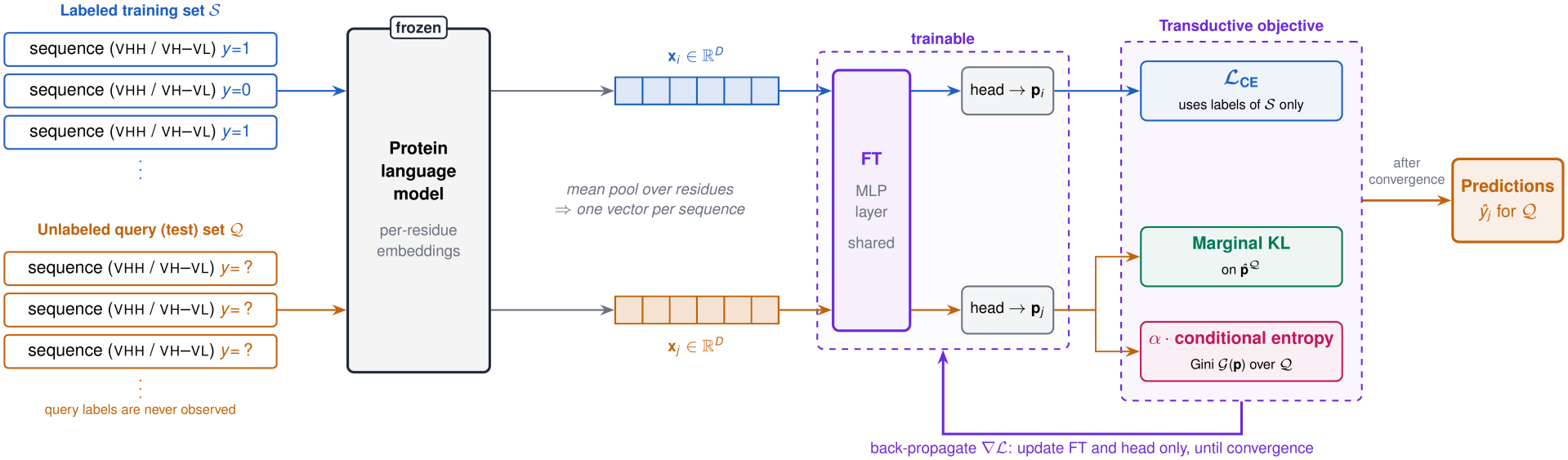
Schematic overview of transductive adaptation with Gini-TIM. Mean-pooled PLM embeddings are *L*_2_-normalized, optionally transformed through a lightweight non-linear layer (FT), and scored against learnable class prototypes. Supervised training on labeled support cohort S utilizes class-weighted cross-entropy. Adaptation on unlabeled candidate pool Q jointly aligns the predicted marginal distribution with estimated class prior ***π*** via Kullback–Leibler (D_KL_) divergence while sharpening query-instance predictions via Gini impurity regularization.

The two transductive terms act on different quantities: the D_KL_ term keeps the predicted class proportions on the query pool close to the target prior. It acts on the query set, whereas the class weights in the cross-entropy act on the labeled set, so the two address imbalance at different sets.

The Gini term acts as a smooth, bounded entropy minimizer that drives individual predictions toward decisive class boundaries. Unlike canonical TIM [4], which assumes a uniform class balance, or *α*-TIM [23], which requires tuning an unidentifiable entropy-order parameter *α* at test time, Gini-TIM provides parameter-free conditional sharpening with dynamic prior adaptation. Setting *w*_1_ = *w*_2_ = 0 recovers standard supervised cross-entropy (CE).

### 2.5 Training and adaptation protocols

For every feature representation, we benchmark four methodological configurations: `CE` (linear probe), `FT-CE` (feature transformation with CE), `Gini-TIM` (transductive), and `FT-Gini-TIM` (transductive with feature transformation). The query cohort *Q* corresponds strictly to the unlabeled candidate partition for each respective split. Optimization utilizes AdamW with learning rates of 10^−4^ for class prototypes and 10^−5^ for transformation matrix **W**. Gini-TIM begins with a supervised CE warm-up (2,000 full-batch iterations for scFv; 200 epochs for VHH) before activating transductive loss terms and prior estimation. On scFv-expression, results are reported as mean *±* standard deviation across three random head-initialization seeds on fixed splits. Prototypes are deterministically initialized to class-conditional support centroids 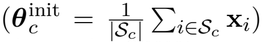, making linear probes deterministic; variation stems from the initialization of **W**. On VHH-polyreactivity, configurations are evaluated across single complete training runs due to larger dataset scale.

### 2.6 Evaluation metrics

Classification performance is evaluated using threshold-free ranking metrics, namely the area under the precision–recall curve (AUC-PR) and the receiver operating characteristic curve (AUC-ROC), alongside threshold-dependent metrics computed at the default maximum a posteriori decision boundary (*ŷ*_*i*_ = argmax_*c*_ *p*_*ic*_): F1-score, Precision, Recall, and the Matthews correlation coefficient (MCC). On the imbalanced scFv benchmark, AUC-PR serves as the primary metric, as its random baseline corresponds to positive prevalence (0.196 on IID-Pooled; 0.147 and 0.245 on CDR holdouts). On VHH Split B (30% to 70% prevalence shift), Macro-F1 replaces binary F1 and AUC-PR, whose unweighted baselines depend directly on test prevalence; Macro-F1 equally weights performance across both classes, penalizing degenerate majority-class predictions. Zero-shot PLM baselines are computed using wild-type-relative masked pseudo-log-likelihood ratios (LLR; see appendix A.3. Ranking metrics use LLR scores directly, whereas threshold-dependent zero-shot metrics use an F1-maximizing threshold selected on the training partition. Learned classifiers are evaluated using the default argmax decision rule without post-hoc threshold calibration.

## 3 Results

### 3.1 scFv-expression: IID-Pooled benchmark

On the stratified IID-Pooled benchmark (Table 3), zero-shot pseudo-likelihoods provide a weak baseline (AUC-PR of 0.328 for ESM-2 and 0.362 for SaProt-PDB against a random floor of 0.196). Linear probes on frozen representations improve performance modestly (AUC-PR of 0.441 for ESM-2 and 0.501 for SaProt-PDB).

**Table 1:** Overview of curated developability benchmarks. The benchmarks span distinct antibody formats, library designs, dataset scales, positive rates, and distribution-shift regimes.

| **Property / Axis** | **scFv-expression** | **VHH-polyreactivity** |
|---|---|---|
| Source study | [2], via FLAb2 [5] | [6] |
| Target property | Recombinant expression | Polyreactivity (PSR assay) |
| Format | scFv (V<sub>H</sub> + V<sub>L</sub>) | VHH (nanobody) |
| Curated sequences | 2,801 | 135,208 |
| Positive prevalence | 19.6% | 51.4% (Split A: 51.5%; Split B test: 69.8%) |
| Library design | Saturation mutagenesis (CDRH1/CDRH3), single scaf-fold | Synthetic combinatorial llama-mimetic repertoire |
| Evaluation shifts | IID split; two CDR-holdout direc-tions | Sequence novelty (Split A); prevalence shift (Split B) |
| Experimental role | Label scarcity, out-of-distribution CDR generalization | Large-scale screening triage, severe class-prior shift |

**Table 2:**
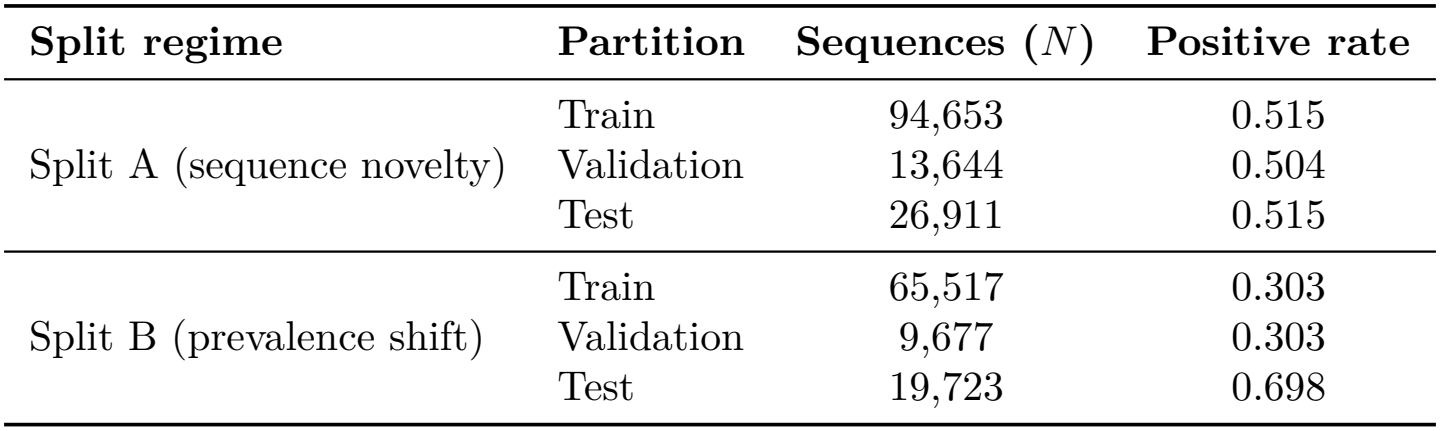
Partition sizes and positive prevalences for the VHH-polyreactivity benchmark.

**Table 3:** Evaluation on the scFv-expression IID-Pooled benchmark (*N*_test_ = 281, 19.6% positive prevalence). Shaded rows indicate non-PLM baselines. Zero-shot rows display Spearman *ρ* against continuous expression and are excluded from best-value markers. Bold values indicate the best performance within a feature family; bold italics indicate the best overall. Values represent mean ± standard deviation across three random initialization seeds.

| **Feature Backbone** | **Method** | **F1** | **Precision** | **Recall** | **AUC-PR** | **AUC-ROC** | **MCC** | **Spearman** |
|---|---|---|---|---|---|---|---|---|
| OneHot | CE | 0.410±0.000 | 0.306±0.000 | 0.618±0.000 | 0.303±0.000 | 0.671±0.000 | 0.225±0.000 | – |
|  | FT-CE | 0.396±0.009 | 0.284±0.023 | 0.667±0.084 | 0.306±0.002 | 0.671±0.007 | 0.202±0.016 | – |
|  | Gini-TIM | 0.393±0.000 | 0.288±0.000 | 0.618±0.000 | 0.291±0.000 | 0.662±0.000 | 0.198±0.000 | – |
|  | FT-Gini-TIM | **0.447**±0.010 | **0.324**±0.013 | **0.721**±0.028 | **0.388**±0.012 | **0.720**±0.011 | **0.284**±0.016 | – |
| ESM-2 t33-650M | Zero-shot | 0.321 | 0.213 | 0.655 | 0.328 | 0.612 | 0.054 | 0.219 |
|  | CE | 0.438±0.000 | 0.317±0.000 | **0.709**±0.000 | 0.441±0.000 | 0.724±0.000 | 0.270±0.000 | – |
|  | FT-CE | 0.595±0.021 | **0.569**±0.017 | 0.624±0.028 | 0.627±0.012 | **0.833**±0.003 | 0.492±0.026 | – |
|  | Gini-TIM | 0.429±0.000 | 0.307±0.000 | **0.709**±0.000 | 0.423±0.000 | 0.714±0.000 | 0.255±0.000 | – |
|  | FT-Gini-TIM | ***0.608***±0.013 | 0.547±0.024 | 0.685±0.028 | **0.635**±0.009 | 0.830±0.001 | ***0.504***±0.017 | – |
| ESM-2 (LoRA) | CE | 0.538±0.000 | 0.416±0.000 | **0.764**±0.000 | 0.562±0.000 | 0.837±0.000 | 0.416±0.000 | – |
|  | FT-CE | 0.588±0.007 | ***0.607***±0.012 | 0.570±0.011 | 0.579±0.012 | 0.850±0.003 | 0.491±0.009 | – |
|  | Gini-TIM | **0.607**±0.000 | 0.512±0.000 | 0.745±0.000 | 0.554±0.000 | **0.858**±0.000 | ***0.504***±0.000 | – |
|  | FT-Gini-TIM | 0.597±0.008 | 0.537±0.014 | 0.673±0.000 | **0.589**±0.004 | 0.855±0.003 | 0.490±0.011 | – |
| SaProt-PDB | Zero-shot | 0.347 | 0.259 | 0.527 | 0.362 | 0.643 | 0.130 | 0.251 |
|  | CE | 0.515±0.000 | 0.379±0.000 | 0.800±0.000 | 0.501±0.000 | 0.804±0.000 | 0.388±0.000 | – |
|  | FT-CE | 0.541±0.017 | 0.493±0.026 | 0.600±0.018 | 0.652±0.009 | 0.853±0.005 | 0.419±0.024 | – |
|  | Gini-TIM | 0.523±0.000 | 0.385±0.000 | ***0.818***±0.000 | 0.458±0.000 | 0.800±0.000 | 0.402±0.000 | – |
|  | FT-Gini-TIM | **0.597**±0.011 | **0.517**±0.025 | 0.709±0.036 | ***0.680***±0.011 | ***0.869***±0.003 | **0.490**±0.014 | – |

#### Feature transformation delivers primary performance gains

Incorporating FT provides substantial improvements across PLMs, increasing AUC-PR from 0.441 to 0.627 for ESM-2 (+0.186) and from 0.501 to 0.652 for SaProt-PDB (+0.151), alongside substantial MCC increases (0.270 to 0.492 for ESM-2). Conversely, FT yields negligible improvements on raw OneHot encodings (0.303 to 0.306), indicating that FT specifically unlocks non-linear structures embedded within pretrained PLM representations.

#### Gini-TIM provides modest, setting-dependent gains

Coupling transductive adaptation with FT (`FT-Gini-TIM`) achieves the highest overall performance on SaProt-PDB (AUC-PR = 0.680, AUC-ROC = 0.869) and OneHot (AUC-PR = 0.388). For ESM-2, the transductive increment is modest (AUC-PR = 0.635 *±* 0.009 vs. 0.627 *±* 0.012). In the absence of FT, transductive learning fails to improve over CE in this setting, demonstrating that adaptive query regularization requires adequate parameter capacity in the downstream head. LoRA fine-tuning enhances linear probe performance on ESM-2 (AUC-PR = 0.562), but remains below `FT-Gini-TIM` (0.635).

### 3.2 scFv-expression: Generalization under CDR holdout

Under directional CDR holdout (Table 4), where mutational diversity shifts entirely between CDRH1 and CDRH3 loops, no single adaptation strategy uniformly dominates.

**Table 4:** Evaluation under CDR-holdout distribution shift. Left: Trained on CDRH1, evaluated on CDRH3 (*N*_test_ = 1,406, prevalence 0.147). Right: Trained on CDRH3, evaluated on CDRH1 (*N*_test_ = 1,394, prevalence 0.245). ^†^ marks degenerate classifiers exhibiting near-total positive prediction collapse. Zero-shot and ^†^ rows are excluded from best-value markers. Bold values indicate the best performance within a feature family; bold italics indicate the best overall.

| **Feature Backbone** | **Method** | **CDRH1 → CDRH3 (***N* = 1,406**, 14.7% Pos.)** |  |  |  |  |  | **CDRH3 → CDRH1 (***N* = 1,394**, 24.5% Pos.)** |  |  |  |  |  |
|  |  | **F1** | **Prec** | **Recall** | **AUC-PR** | **MCC** | **Spear.** | **F1** | **Prec** | **Recall** | **AUC-PR** | **MCC** | **Spear.** |
|---|---|---|---|---|---|---|---|---|---|---|---|---|---|
| OneHot | CE | 0.282±0.000 | 0.206±0.000 | 0.447±0.000 | 0.241±0.000 | 0.115±0.000 | – | 0.340±0.000 | 0.274±0.000 | 0.447±0.000 | 0.267±0.000 | 0.055±0.000 | – |
|  | FT-CE | 0.325±0.020 | ***0.263***±0.020 | 0.429±0.034 | 0.253±0.027 | 0.183±0.026 | – | 0.339±0.035 | **0.306**±0.007 | 0.387±0.086 | **0.300**±0.003 | 0.095±0.021 | – |
|  | Gini-TIM | 0.309±0.000 | 0.212±0.000 | 0.568±0.000 | 0.259±0.000 | 0.149±0.000 | – | 0.357±0.000 | 0.275±0.000 | 0.509±0.000 | 0.268±0.000 | 0.063±0.000 | – |
|  | FT-Gini-TIM | ***0.351***±0.025 | 0.242±0.015 | **0.639**±0.070 | **0.288**±0.031 | ***0.214***±0.039 | – | **0.379**±0.016 | 0.294±0.030 | **0.538**±0.038 | 0.296±0.021 | **0.098**±0.049 | – |
| ESM-2 t33-650M | Zero-shot | 0.288 | 0.168 | 0.995 | 0.268 | 0.157 | 0.470 | 0.222 | 0.344 | 0.164 | 0.311 | 0.083 | 0.296 |
|  | CE | 0.289±0.000 | 0.180±0.000 | 0.723±0.000 | 0.189±0.000 | 0.114±0.000 | – | 0.410±0.000 | 0.262±0.000 | 0.939±0.000 | 0.287±0.000 | 0.106±0.000 | – |
|  | FT-CE | 0.231±0.008 | 0.151±0.008 | 0.485±0.008 | **0.244**±0.007 | 0.012±0.021 | – | 0.356±0.001 | 0.247±0.001 | 0.633±0.002 | 0.403±0.004 | 0.006±0.003 | – |
|  | Gini-TIM | **0.296**±0.000 | 0.183±0.000 | **0.772**±0.000 | 0.187±0.000 | **0.132**±0.000 | – | **0.421**±0.000 | **0.278**±0.000 | 0.871±0.000 | 0.294±0.000 | **0.138**±0.000 | – |
|  | FT-Gini-TIM | 0.289±0.032 | **0.191**±0.027 | 0.594±0.018 | 0.204±0.028 | 0.112±0.055 | – | 0.393±0.003 | 0.247±0.002 | ***0.973***±0.009 | ***0.579***±0.002 | 0.015±0.021 | – |
| ESM-2 (LoRA) | CE<sup>†</sup> | 0.256±0.000 | 0.147±0.000 | 1.000±0.000 | 0.121±0.000 | 0.000±0.000 | – | 0.394±0.000 | 0.245±0.000 | 1.000±0.000 | 0.205±0.000 | 0.000±0.000 | – |
|  | FT-CE<sup>†</sup> | 0.259±0.001 | 0.149±0.000 | 1.000±0.000 | 0.581±0.001 | 0.049±0.004 | – | 0.377±0.003 | 0.238±0.002 | 0.909±0.006 | 0.434±0.000 | −0.065±0.016 | – |
|  | Gini-TIM<sup>†</sup> | 0.256±0.000 | 0.147±0.000 | 1.000±0.000 | 0.118±0.000 | 0.000±0.000 | – | 0.394±0.000 | 0.245±0.000 | 1.000±0.000 | 0.202±0.000 | 0.000±0.000 | – |
|  | FT-Gini-TIM<sup>†</sup> | 0.256±0.001 | 0.147±0.000 | 0.998±0.003 | 0.571±0.002 | 0.010±0.016 | – | 0.393±0.001 | 0.245±0.001 | 0.995±0.003 | 0.599±0.009 | −0.044±0.020 | – |
| SaProt-PDB | Zero-shot | 0.263 | 0.151 | 1.000 | 0.306 | 0.074 | 0.472 | 0.174 | 0.440 | 0.108 | 0.344 | 0.115 | 0.307 |
|  | CE | 0.286±0.000 | 0.168±0.000 | ***0.976***±0.000 | 0.351±0.000 | 0.143±0.000 | – | 0.439±0.000 | 0.429±0.000 | 0.450±0.000 | 0.395±0.000 | 0.251±0.000 | – |
|  | FT-CE | **0.307**±0.006 | **0.188**±0.005 | 0.850±0.005 | 0.194±0.005 | **0.163**±0.011 | – | 0.416±0.003 | 0.293±0.005 | **0.721**±0.017 | 0.412±0.009 | 0.136±0.008 | – |
|  | Gini-TIM | 0.283±0.000 | 0.165±0.000 | ***0.976***±0.000 | ***0.389***±0.000 | 0.134±0.000 | – | ***0.460***±0.000 | ***0.445***±0.000 | 0.477±0.000 | 0.382±0.000 | ***0.277***±0.000 | – |
|  | FT-Gini-TIM | 0.266±0.001 | 0.156±0.001 | 0.919±0.038 | 0.161±0.006 | 0.066±0.008 | – | 0.454±0.024 | 0.409±0.104 | 0.580±0.194 | **0.443**±0.022 | 0.247±0.084 | – |

#### Divergence between continuous ranking and thresholded metrics

On CDRH3 → CDRH1, frozen ESM-2 with `FT-Gini-TIM` achieves the highest continuous ranking precision (AUC-PR = 0.579 *±* 0.002 vs. 0.287 for CE), yet its default argmax decision boundary collapses (Recall = 0.973, MCC = 0.015). This illustrates that strong candidate-ranking performance can coexist with poor threshold-dependent classification under CDR distribution shift.

#### Degeneracy of LoRA fine-tuning under CDR shift

At the default decision rule, LoRA-adapted ESM-2 heads predict almost exclusively the positive class under CDR holdout across all eight CDR-holdout configurations (Recall ≥ 0.909, MCC ≈ 0). Despite retaining useful ranking performance in selected configurations (AUC-PR approximately 0.58), LoRA-adapted classifiers exhibit near-total positive-class prediction collapse at the default decision boundary.

### 3.3 VHH-polyreactivity: Split A (Sequence novelty)

On the large-scale VHH benchmark with matched class prevalence (Table 5), frozen linear probes establish a strong performance baseline (MCC = 0.574 for ESM-2; 0.585 for SaProt-PDB).

**Table 5:**
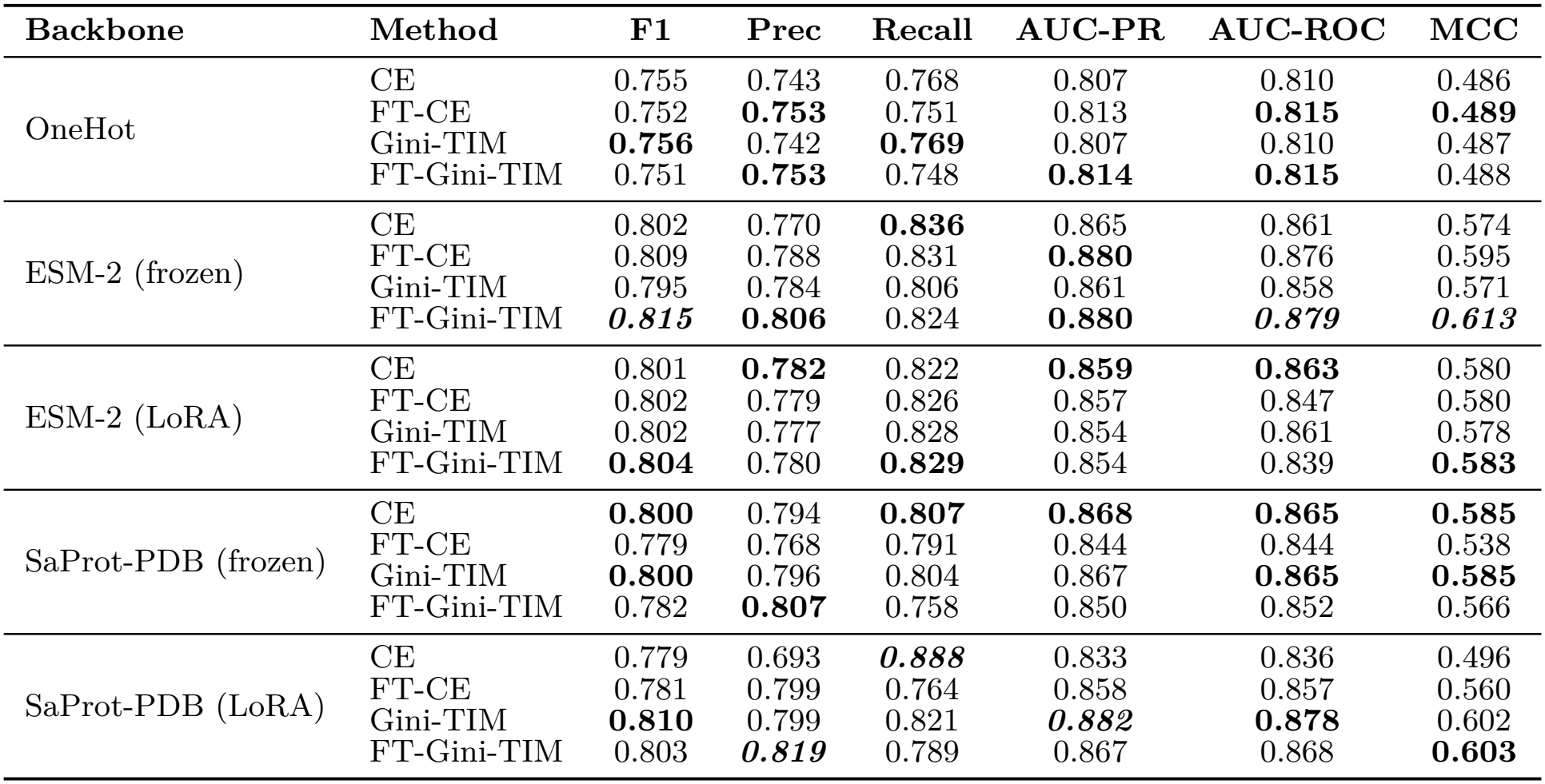
VHH-polyreactivity benchmark on Split A (sequence novelty, *N*_test_ = 26,911, 51.5% positive prevalence). Group-disjoint folds prevent leakage across shared CDR1+CDR2 or CDR3 motifs. Bold values indicate the best performance within a feature family; bold italics indicate the best overall.

#### Gini-TIM provides its largest gain when the supervised probe is weak

When linear probes perform adequately, Gini-TIM matches CE performance. However, for SaProt-PDB adapted with LoRA—where supervised CE yields a degraded classifier (MCC = 0.496)—`Gini-TIM` raises MCC by +0.106 to 0.602, achieving the highest AUC-PR (0.882) in the table. Frozen ESM-2 paired with `FT-Gini-TIM` achieves the highest overall accuracy (MCC = 0.613, F1 = 0.815).

### 3.4 VHH-polyreactivity: Split B (Prevalence shift)

Under compound sequence novelty and severe prevalence shift (30.3% positive training to 69.8% positive test; Table 6), inductive baseline classifiers suffer threshold miscalibration.

**Table 6:** VHH-polyreactivity benchmark on Split B (prevalence shift: 30.3% train → 69.8% test; *N*_test_ = 19,723). Macro-F1 evaluates unweighted balanced performance across both classes. Bold values indicate the best performance within a feature family; bold italics indicate the best overall.

| **Backbone** | **Method** | **Macro-F1** | **Prec** | **Recall** | **AUC-ROC** | **MCC** |
|---|---|---|---|---|---|---|
| OneHot | CE | 0.727 | 0.867 | 0.765 | 0.811 | 0.465 |
|  | FT-CE | 0.725 | **0.872** | 0.751 | 0.817 | 0.465 |
|  | Gini-TIM | **0.728** | 0.865 | **0.771** | 0.811 | 0.466 |
|  | FT-Gini-TIM | 0.725 | **0.872** | 0.752 | **0.818** | **0.467** |
| ESM-2 (frozen) | CE | 0.776 | 0.888 | ***0.820*** | ***0.879*** | 0.557 |
|  | FT-CE | 0.749 | ***0.927*** | 0.716 | ***0.879*** | 0.540 |
|  | Gini-TIM | 0.770 | 0.894 | 0.799 | 0.862 | 0.549 |
|  | FT-Gini-TIM | ***0.787*** | 0.903 | **0.815** | 0.841 | ***0.584*** |
| ESM-2 (LoRA) | CE | 0.722 | **0.915** | 0.683 | 0.848 | 0.494 |
|  | FT-CE | 0.717 | 0.914 | 0.677 | 0.837 | 0.487 |
|  | Gini-TIM | **0.737** | 0.911 | **0.716** | **0.851** | **0.512** |
|  | FT-Gini-TIM | 0.729 | 0.914 | 0.698 | 0.834 | 0.503 |
| SaProt-PDB (frozen) | CE | 0.775 | 0.894 | 0.808 | **0.864** | 0.559 |
|  | FT-CE | 0.712 | 0.901 | 0.685 | 0.837 | 0.470 |
|  | Gini-TIM | **0.776** | 0.894 | **0.810** | **0.864** | **0.560** |
|  | FT-Gini-TIM | 0.747 | **0.902** | 0.747 | 0.844 | 0.520 |
| SaProt-PDB (LoRA) | CE | 0.746 | 0.874 | 0.789 | 0.830 | 0.501 |
|  | FT-CE | 0.721 | **0.916** | 0.682 | 0.854 | 0.493 |
|  | Gini-TIM | **0.782** | 0.907 | **0.800** | ***0.879*** | **0.576** |
|  | FT-Gini-TIM | 0.759 | 0.908 | 0.759 | 0.862 | 0.542 |

#### FT-CE induces conservative decision boundaries under prevalence shift

Across all feature backbones, `FT-CE` decreases Macro-F1 and and generally reduces MCC relative to linear CE (e.g., MCC drops from 0.559 to 0.470 on frozen SaProt-PDB). While Precision increases (reaching 0.927 for ESM-2), Recall drops sharply from 0.820 to 0.716. Because AUC-ROC remains stable (0.879), this degradation represents a threshold miscalibration rather than a loss of ranking resolution. Transductive alignment in `FT-Gini-TIM` restores balanced sensitivity, achieving the top MCC on frozen ESM-2 (0.584) and SaProt-PDB LoRA (0.576).

#### Impact of homology split methodology

Evaluating the same models on the uncurated NbBench MMseqs2 cluster split [25] reveals the inverse trend: FT improves MCC across all comparisons (Supplementary Table 8; e.g., frozen ESM-2 MCC rises from 0.559 to 0.693 with `FT-CE`).

Because the NbBench split clustered positive and negative classes independently and retained uncleaned sequences, sequence redundancy between partitions may allow higher-capacity FT heads to exploit local sequence homology.

## 4 Discussion

Across two curated antibody benchmarks spanning four distribution-shift regimes, empirical evaluation indicates that no single adaptation framework universally dominates:

**Feature Transformation (FT)** captures the largest gains in data-constrained regimes with close evolutionary relatives (IID-Pooled), demonstrating that frozen PLM embeddings contain latent developability signals not linearly accessible to standard prototype classifiers.

**Gini-TIM** yields modest, label-free gains on top of FT in scarce-label regimes and acts as a robust regularizer when inductive linear probes fail.

Under explicit **CDR loop holdout**, adaptation maintains high continuous ranking fidelity, but uncalibrated default argmax decision rules collapse, highlighting an operational divide between candidate triage and automated binary gating.

### Representational capacity versus label scale

Labeled cohort scale strongly governs adaptation utility. On scFv-expression (*N* ≈ 2,000 labeled variants), lightweight non-linear transformations yield substantial performance leaps. On the large-scale VHH benchmark (*N* ≈ 65,000–95,000 labeled clones), linear probes are already highly optimized, leaving transductive query adaptation as a mechanism for incremental refinement.

### Computational feasibility for screening campaigns

Because Gini-TIM optimizes only lightweight classification heads and transformation layer on frozen embeddings, it offers high computational efficiency for iterative screening batches. On scFv-expression (*N* = 281 query variants), complete transductive adaptation and prior estimation requires 298.5 s, followed by inference in 0.022s (22 ms).

### Methodological limitations

First, the benchmark uses curated, fixed splits representing predefined distribution-shift scenarios. Reported scFv variability therefore reflects head-initialization seeds rather than variability across alternative dataset partitions. VHH results are based on single complete runs, given the substantially larger labeled dataset and minibatch-based fine-tuning, so small numerical differences are interpreted cautiously. Second, the benchmarks cover recombinant expression in a single-scaffold scFv library and polyreactivity in a synthetic VHH repertoire, rather than the full range of antibody developability properties, warranting future exploration across additional properties and antibody formats. Third, threshold-dependent classification results are based on the default argmax decision rule, without post-hoc threshold selection or calibration under distribution shift.

## Acknowledgements

This work was supported by AstraZeneca. The authors would like to thank all contributors to AstraZeneca’s MLAB project.

## Declaration of generative AI and AI-assisted technologies

The authors used AI tools during manuscript preparation for reviewing and editing the text and take full responsibility for the content of the publication.

## A Appendix

### A.1 Training and optimization details

All feature vectors are *L*_2_-normalized: **x**_*i*_ ← **x**_*i*_*/*∥**x**_*i*_∥_2_. Prototypes are initialized as empirical class centroids from the support set: 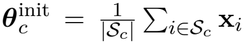. Optimization uses the AdamW optimizer with learning rate 10^−4^ for the prototypes and 10^−5^ for the feature-transformation matrix, with temperature fixed at *τ* = 15. Full-batch training is used for scFv-expression (up to 20,000 iterations); mini-batch training (batch size 4,096 for labeled CE loss, full query pool for transductive loss) is used for VHH (up to 20,000 epochs). Training terminates early when the smoothed relative training loss improvement falls below 1 *×* 10^−4^ over a sliding window of 500 steps.

The target query prior ***π*** is initialized at the conclusion of the supervised warm-up as the mean predicted query distribution 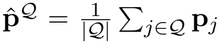, and subsequently refreshed at optimization steps *{*1, 10, 20, 30, 50, 100, 200, 300, 500*}* post-warmup.

### A.2 LoRA parameter-efficient fine-tuning configuration

LoRA adaptation was implemented via the HuggingFace PEFT library using rank *r* = 16, scaling parameter *α* = 32, and dropout 0.1, optimized over 5 epochs with batch size 8 and learning rate 10^−4^. LoRA adapter matrices were targeted to query, key, value, and output projection layers in multi-head attention modules and feed-forward layers. On scFv-expression, SaProt-PDB LoRA fine-tuning resulted in complete collapse to the majority negative class during support-set adaptation, and is consequently excluded from main benchmark comparisons

### A.3 Zero-shot masked pseudo-likelihood

Zero-shot PLM baselines are computed as wild-type relative masked pseudo-log-likelihood ratios (LLR):

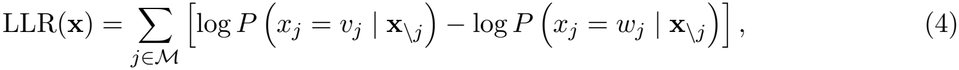

where *M* denotes mutated positions, *v*_*j*_ the variant amino acid, and *w*_*j*_ the wild-type residue. A higher LLR means a variant closer to WT under the model. AUC-PR, AUC-ROC and Spearman correlation with *ER* use the LLR ranking directly. For F1, Precision, Recall and MCC we pick the threshold that maximizes F1 on the training set.

### A.4 Target-prior estimation ablation

To validate dynamic query prior estimation, we compared model-based prior estimation against ground-truth test prevalence on the stratified scFv IID-Pooled split (Table 7). Dynamic prior estimation achieved comparable ranking and classification metrics without requiring oracle knowledge of test prevalence.

**Table 7:** Target-prior ablation on scFv-expression IID-Pooled (*N*_test_ = 281). Comparison of dynamic model-based prior estimation against oracle test prevalence (0.804 negative / 0.196 positive) using `FT-Gini-TIM`. Values represent mean *±* standard deviation across three seeds.

| **Feature Backbone** | **Prior *π* Formulation** | **F1** | **Precision** | **Recall** | **AUC-PR** | **AUC-ROC** | **MCC** |
|---|---|---|---|---|---|---|---|
| ESM-2 t33-650M | Model-based (dynamic) | 0.608±0.013 | 0.547±0.024 | **0.685**±0.028 | **0.635**±0.009 | **0.830**±0.001 | 0.504±0.017 |
|  | Test prevalence (oracle) | **0.612**±0.006 | **0.612**±0.006 | 0.612±0.011 | 0.629±0.015 | 0.819±0.004 | **0.518**±0.007 |
| SaProt-PDB | Model-based (dynamic) | **0.597**±0.011 | 0.517±0.025 | **0.709**±0.036 | 0.680±0.011 | 0.869±0.003 | **0.490**±0.014 |
|  | Test prevalence (oracle) | 0.582±0.026 | **0.595**±0.013 | 0.570±0.038 | **0.691**±0.005 | **0.870**±0.001 | 0.483±0.028 |

### A.5 Evaluation on the uncurated NbBench cluster split

Table 8 reports performance across models evaluated on the MMseqs2 70% sequence identity cluster split of Harvey *et al*. distributed by NbBench [25]. In contrast to our group-disjoint splits, non-linear FT heads uniformly improve MCC across all architectures due to unpartitioned CDR homology.

**Table 8:** Comparative benchmark on the uncurated NbBench cluster split (*N*_test_ = 25,007, 53.8% positive prevalence).

| **Feature Backbone** | **Method** | **F1** | **Precision** | **Recall** | **AUC-PR** | **AUC-ROC** | **MCC** |
|---|---|---|---|---|---|---|---|
| OneHot | CE | **0.759** | 0.754 | **0.764** | 0.812 | 0.806 | 0.475 |
|  | FT-CE | 0.757 | **0.766** | 0.748 | 0.818 | **0.813** | **0.481** |
|  | Gini-TIM | **0.759** | 0.755 | 0.763 | 0.812 | 0.806 | 0.476 |
|  | FT-Gini-TIM | 0.758 | 0.764 | 0.753 | **0.819** | **0.813** | **0.481** |
| ESM-2 (frozen) | CE | 0.796 | 0.798 | 0.794 | 0.861 | 0.854 | 0.559 |
|  | FT-CE | **0.854** | **0.873** | **0.836** | **0.925** | **0.920** | **0.693** |
|  | Gini-TIM | 0.795 | 0.796 | 0.793 | 0.860 | 0.853 | 0.557 |
|  | FT-Gini-TIM | 0.842 | 0.862 | 0.823 | 0.919 | 0.911 | 0.668 |
| ESM-2 (LoRA) | CE | 0.879 | 0.885 | 0.873 | 0.940 | ***0.935*** | 0.740 |
|  | FT-CE | ***0.888*** | 0.894 | **0.882** | ***0.943*** | 0.933 | ***0.760*** |
|  | Gini-TIM | 0.881 | 0.891 | 0.872 | 0.938 | ***0.935*** | 0.746 |
|  | FT-Gini-TIM | 0.884 | ***0.901*** | 0.867 | 0.941 | 0.929 | 0.754 |
| SaProt-PDB (frozen) | CE | 0.807 | 0.800 | 0.815 | 0.868 | 0.862 | 0.578 |
|  | FT-CE | 0.831 | 0.849 | 0.813 | **0.903** | 0.895 | 0.643 |
|  | Gini-TIM | 0.807 | 0.798 | **0.816** | 0.867 | 0.862 | 0.576 |
|  | FT-Gini-TIM | **0.835** | **0.850** | 0.820 | **0.903** | **0.896** | **0.650** |
| SaProt-PDB (LoRA) | CE | 0.789 | 0.698 | ***0.908*** | 0.834 | 0.831 | 0.489 |
|  | FT-CE | 0.825 | 0.845 | 0.806 | **0.901** | **0.893** | 0.633 |
|  | Gini-TIM | 0.808 | 0.798 | 0.818 | 0.868 | 0.862 | 0.578 |
|  | FT-Gini-TIM | **0.828** | **0.850** | 0.807 | **0.901** | **0.893** | **0.640** |

### A.6 Reproducibility and computational environment

All experiments were implemented in Python 3.10 and PyTorch 2.6.0 using CUDA 12.2 on a NVIDIA A100 GPUs (40GB VRAM). Pretrained PLMs were loaded via `fair-esm` (ESM-2) and HuggingFace Transformers (SaProt).

